# Low-Dose Rotenone Induces Mitochondrial Oxidative Stress and Reduces Neurite Number in Differentiated SH-SY5Y Cells: Attenuation by Lithium

**DOI:** 10.64898/2026.12.14.773952

**Authors:** Batin Gulec, Burcu Ekinci Gorgun, Sinem Balaç, Deniz Ceylan, Kemal Ugur Tufekci, Sermin Genc

## Abstract

Mitochondrial dysfunction is a shared pathophysiological feature of bipolar disorder and Parkinson’s disease. However, most *in vitro* models expose undifferentiated cells to high toxin concentrations, producing rapid cell death rather than the gradual bioenergetic impairment thought to characterize early disease. Here, we aimed to establish a model of mild mitochondrial dysfunction in retinoic acid-differentiated SH-SY5Y cells using low-dose rotenone and to evaluate the protective potential of lithium. Differentiated cells were exposed to 10 pM rotenone for 96 h, with or without 1 mM lithium chloride during the final 48 h. Metabolic viability (WST-8 assay), cytotoxicity (propidium iodide staining), neurite morphology, mitochondrial superoxide (MitoSOX Red), and the expression or phosphorylation of SIRT1, AMPK, AKT, and ERK1/2 were assessed. Rotenone increased mitochondrial oxidant levels and the proportion of propidium iodide-positive cells, indicating modest but measurable cell death, without a detectable reduction in metabolic viability. Rotenone also reduced the number of neurites per cell, whereas average neurite length was unaffected, indicating a selective impairment of neurite initiation. Lithium chloride co-treatment reduced mitochondrial superoxide levels and propidium iodide positivity, and increased neurite number relative to rotenone alone. No significant changes were observed in any of the signaling proteins examined, suggesting that the stress remained below the threshold required to activate canonical stress-response pathways. Together, these findings suggest that stressed but viable neuron-like cells offer an *in vitro* model for bipolar disorder and support a mitochondria-stabilizing role for lithium.

## Introduction

Bipolar disorder (BD) is a relapsing–remitting psychiatric disorder characterized by recurrent episodes of mania or hypomania and depression, typically emerging in early adulthood, whereas Parkinson’s disease (PD) is a neurodegenerative disorder that usually develops later in life and is characterized by both motor and non-motor symptoms (1, 2). Despite their distinct clinical presentations, BD and PD share several features, including depression, sleep disturbances, and cognitive impairment, and exhibit a strong bidirectional association, with individuals with BD having an approximately threefold increased risk of developing PD and patients with PD being more likely to subsequently receive a diagnosis of BD (3). At the neurobiological level, both disorders involve dopaminergic dysregulation; accordingly, dopaminergic therapies used in PD may induce hypomania or mania, whereas antipsychotic medications used in BD can cause parkinsonian symptoms (3). Further supporting a common pathophysiological basis, accumulating evidence implicates mitochondrial dysfunction as a shared mechanism underlying both disorders (3).

Over the past two decades, mitochondrial dysfunction has emerged as a shared cellular vulnerability linking these conditions (4, 5). In PD, dopaminergic neurons of the substantia nigra exhibit markedly reduced complex I activity, which renders them highly susceptible to oxidative damage, and complex I inhibitors such as rotenone can reproduce this pathology experimentally (6, 7). In BD, brain imaging studies reveal disrupted energy metabolism, and tissue studies consistently report reduced activity of mitochondrial complexes I and IV (8, 9). These observations converge on three interrelated cellular abnormalities: impaired electron transport, excessive production of reactive oxygen species (ROS), and dysregulated calcium handling (10). Both disorders are also characterized by deficient mitophagy (11, 12). Whereas severe mitochondrial failure leads to the loss of dopaminergic neurons in PD, milder dysfunction may destabilize mood-regulating circuits in BD without causing overt cell death. This framework suggests that mitochondria-targeted therapies could benefit both conditions and that modeling mild mitochondrial stress, rather than acute toxicity, may be essential for understanding early disease mechanisms.

To date, most studies of mitochondrial toxicity expose undifferentiated neuroblastoma cells to high nanomolar concentrations of rotenone. Such high-dose paradigms cause rapid cytotoxicity and therefore fail to model the mild mitochondrial dysfunction that characterizes the initial phases of disease (13). At picomolar rather than nanomolar concentrations, rotenone produces a distinct phenotype: instead of killing cells, it induces a compromised state in which ROS levels increase and mitochondrial membrane potential declines slightly, without progression to apoptosis (13). This mild dysfunction paradigm may therefore be more relevant to early-stage disease than the acute toxicity observed at higher doses (5). Damri et al. (13) showed that 72–96 h of low-dose rotenone exposure produced reproducible, non-lethal mitochondrial stress in SH-SY5Y neuroblastoma cells, which was partially reversed by autophagy inducers and antioxidants. However, that study used undifferentiated cells, which are easier to maintain but less neuron-like. Differentiated SH-SY5Y cells provide a suitable platform, as they extend neurites, depend on oxidative phosphorylation, and express markers of mature neurons (14). Yet the effects of low-dose rotenone have not been systematically characterized in these cells, and it remains unknown whether the protective effects of lithium extend to this more physiologically relevant model.

Lithium, which has been prescribed for BD since the 1960s, is increasingly recognized for effects that extend beyond mood stabilization, including the protection of mitochondria. Lithium has been reported to enhance respiratory capacity, reduce oxidative damage, and promote the autophagic clearance of damaged organelles (15, 16). Among the candidate rescue agents tested by Damri et al. (13) in their low-dose rotenone model, including rapamycin, N-acetylcysteine, trehalose, and lithium, only lithium consistently restored mitochondrial function, reduced ROS, and preserved cell viability. This may reflect the ability of lithium to engage multiple protective pathways simultaneously, strengthening antioxidant defenses while enhancing the autophagic clearance of damaged organelles. Nevertheless, whether lithium can rescue neurons experiencing mild, chronic mitochondrial stress has not been tested in differentiated neuronal cells.

The aim of this study was therefore to establish a physiologically relevant *in vitro* model of mild mitochondrial dysfunction by exposing retinoic acid (RA)-differentiated SH-SY5Y cells to low-dose rotenone, and to determine whether lithium co-treatment attenuates the resulting deficits. We hypothesized that exposure to 10 pM rotenone for 96 h would induce mild mitochondrial dysfunction, characterized by elevated ROS and impaired neurite outgrowth without the extensive cell death observed in high-dose studies, thereby recapitulating the early, preclinical stages of mitochondrial dysfunction seen in disorders such as PD and BD. To characterize this state, we assessed cell viability (WST-8), cytotoxicity (propidium iodide staining), mitochondrial oxidative stress (MitoSOX), neurite morphology (number and length), and the expression or phosphorylation of sirtuin 1 (SIRT1), adenosine monophosphate-activated protein kinase (AMPK), protein kinase B (AKT), and extracellular signal-regulated kinases 1 and 2 (ERK1/2).

## Methods

### Cell Culture and Neuronal Differentiation

The human neuroblastoma SH-SY5Y cell line (female origin; ATCC CRL-2266; American Type Culture Collection, Manassas, VA, USA; RRID: CVCL_0019) was cultured in Dulbecco’s Modified Eagle Medium/Nutrient Mixture F-12 (DMEM/F-12) supplemented with 10% fetal bovine serum (FBS), 1% L-glutamine, and 1% penicillin–streptomycin at 37 °C in a humidified atmosphere containing 5% CO₂, on culture surfaces coated with 10 µg/mL laminin. The medium was replaced twice weekly, and cells were subcultured weekly upon reaching 80% confluency. For neuronal differentiation, cells were maintained for 7 days in Neurobasal medium supplemented with 2% B27 supplement (50×), 1% L-glutamine, and 10 µM RA. All reagents, antibodies, and equipment used in this study are listed in Supplementary Table S1.

### Experimental Design and Treatments

For imaging and viability assays, cells were seeded in 96-well plates coated with 4.8 µg/mL laminin at a density of 3 × 10³ cells per well in 200 µL of DMEM/F-12 supplemented with 10% FBS, 1% L-glutamine, and 1% penicillin–streptomycin, allowed to attach overnight, and then differentiated as described above. Following differentiation, cells were assigned to four groups: (i) control; (ii) rotenone, 10 pM for 96 h; (iii) lithium chloride (LiCl), 1 mM during the final 48 h of the 96-h treatment period; and (iv) rotenone + LiCl, 10 pM rotenone for 96 h with 1 mM LiCl added during the final 48 h (Fig. 1a). The medium was refreshed once, after the first 48 h of the 96-h treatment period, at which point fresh rotenone was re-added and LiCl was added to the corresponding groups. Rotenone was dissolved in dimethyl sulfoxide (DMSO) to prepare a 10 mM stock solution, which was serially diluted (10 mM → 10 µM → 10 pM) to the working concentration, yielding a negligible final DMSO concentration (<0.0001%); control cultures received an equivalent volume of DMSO.

**Fig. 1.**
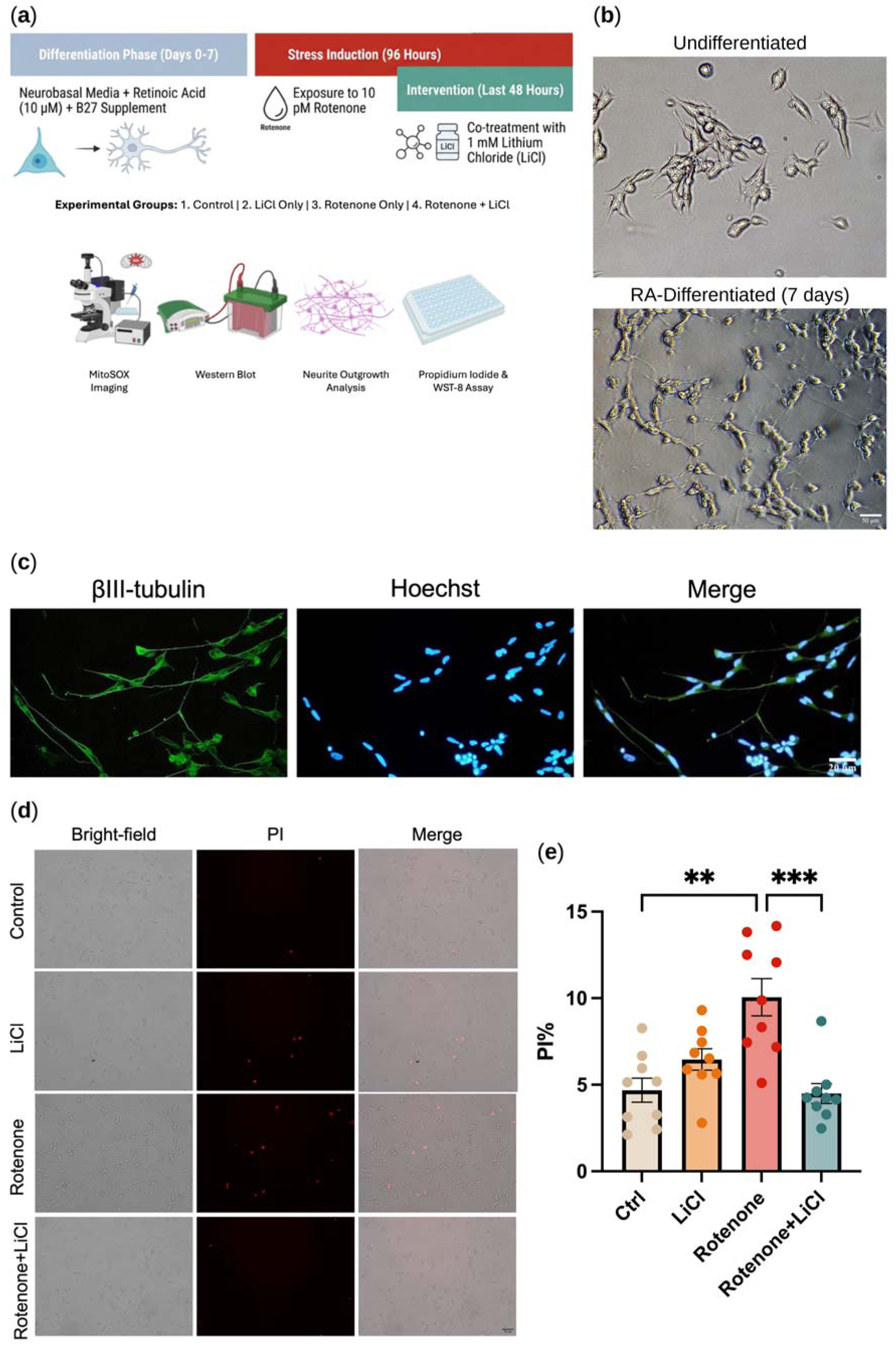
Experimental design, neuronal differentiation, and cytotoxicity in differentiated SH-SY5Y cells. **a** Schematic overview of the experimental design and analytical workflow. SH-SY5Y cells were differentiated for 7 days in Neurobasal medium containing 10 µM retinoic acid (RA) and B27 supplement, exposed to 10 pM rotenone for 96 h, and co-treated with 1 mM lithium chloride (LiCl) during the final 48 h. Four experimental groups were analyzed: control, LiCl, rotenone, and rotenone + LiCl. Readouts included MitoSOX imaging, Western blotting, neurite outgrowth analysis, propidium iodide (PI) staining, and WST-8 assay. The schematic was drawn by the authors and refined using Gemini 3.1 Pro (Google). **b** Phase-contrast images of undifferentiated (top) and RA-differentiated (bottom) SH-SY5Y cells. Undifferentiated cells display a compact, rounded morphology with virtually no neurite extension, typical of proliferating neuroblastoma cells, whereas after 7 days in differentiation medium, cells display extended neurites, elongated cell bodies, and a polarized, neuron-like appearance. Scale bar = 50 µm. **c** βIII-tubulin immunofluorescence staining of differentiated SH-SY5Y cells. βIII-tubulin (green) labels the neurite network, and Hoechst 33342 (blue) labels nuclei; the merged image shows that βIII-tubulin expression is restricted to differentiated, neurite-bearing cells. Scale bar = 20 µm. **d** Cytotoxicity assessed by PI staining. Representative bright-field, PI (red, dead or dying cells), and merged images. Images were acquired using identical exposure settings; scale bar = 50 µm. **e** Quantification of PI-positive cells (%). Rotenone increased the percentage of PI-positive cells (p < 0.01 vs. control), and LiCl co-treatment reduced this effect (p < 0.001 vs. rotenone). Data were tested for normality and analyzed using the Kruskal–Wallis test with Dunn’s multiple comparison test. n = 9 per group (three microscopic fields from each of three biological replicates). Ctrl, control. Data are presented as mean ± standard error of the mean (SEM); **p < 0.01, ***p < 0.001.

### βIII-Tubulin Immunofluorescence Staining

Differentiated cells in 96-well plates were washed twice with phosphate-buffered saline (PBS, pH 7.4) and fixed with 4% paraformaldehyde in PBS for 15 min at room temperature, followed by three 5-min washes with PBS. Cells were permeabilized with 0.1% Triton X-100 in PBS for 10 min at room temperature, washed twice with PBS, and blocked with 5% bovine serum albumin (BSA) for 1 h at room temperature. Cells were then incubated overnight at 4 °C in a humidified chamber with a mouse monoclonal anti-βIII-tubulin antibody (1:500 in 1% BSA/PBS), washed three times with PBS, and incubated for 1 h at room temperature in the dark with an Alexa Fluor 488-conjugated goat anti-mouse IgG secondary antibody (1:1000 in 1% BSA/PBS). After three further PBS washes, nuclei were counterstained with Hoechst 33342 (1:2000 in PBS; final concentration 5 µg/mL) for 10 min in the dark. Cells were kept in PBS and imaged immediately using an inverted fluorescence microscope (Olympus IX-71; Olympus, Tokyo, Japan) equipped with fluorescein isothiocyanate/green fluorescent protein (FITC/GFP; excitation 488 nm, emission 520 nm) and 4Y,6-diamidino-2-phenylindole (DAPI; excitation 350 nm, emission 461 nm) filter sets. Images were acquired at 40× magnification using identical exposure settings for all experimental groups.

### Neurite Outgrowth Analysis

Neurite outgrowth was quantified in bright-field images acquired at 20× magnification (Olympus IX-71); βIII-tubulin immunostaining was used only to confirm neuronal differentiation. Before analysis, the brightness, sharpness, and contrast of all images were normalized in ImageJ, with identical settings applied to all images across experimental groups. Three fields were acquired per well. A neurite was defined as a process ≥ 10 µm in length, and only neurite-bearing cells were included in the analysis. Neurites were traced manually using ImageJ2 (version 2.14.0/1.54f; RRID:SCR_003070), and cells were counted using the Cell Counter plugin. Neurite tracing and cell counting were performed by an investigator blinded to the experimental groups. Average neurite length was calculated as the total neurite length divided by the number of neurites, and neurite number was calculated as the total number of neurites divided by the number of cells.

### Propidium Iodide Staining

At the end of treatment, propidium iodide (PI; 50 µg/mL) was added to each well and incubated for 15 min at room temperature in the dark. PI-positive cells were visualized using a fluorescence microscope Olympus IX-71, and PI-positive and PI-negative cells (the latter identified in bright-field images) were counted using ImageJ2 (version 2.14.0/1.54f). Results are expressed as the percentage of PI-positive cells.

### WST-8 Cell Viability Assay

Cell viability was assessed using the WST-8-based Cell Counting Kit-8 (CCK-8), in which the tetrazolium salt WST-8 [2-(2-methoxy-4-nitrophenyl)-3-(4-nitrophenyl)-5-(2,4-disulfophenyl)-2H-tetrazolium, monosodium salt] is reduced by cellular dehydrogenases, via the electron carrier 1-methoxy phenazine methosulfate (1-methoxy PMS), to a water-soluble orange formazan product. At the end of treatment, 10 µL of WST-8 solution was added to each well, and plates were incubated for 4 h. Absorbance was measured at 450 nm, with 630 nm as the reference wavelength, using a Varioskan multimode plate reader. Cell viability was calculated as: cell viability (%) = (absorbance of treated sample / absorbance of control) × 100.

### Detection of Mitochondrial Superoxide

Mitochondrial superoxide was detected using MitoSOX Red. At the end of treatment, cells were incubated with MitoSOX Red (5 µM) for 15 min at 37 °C in the dark, counterstained with Hoechst 33342, and imaged using a fluorescence microscope. The percentage of MitoSOX-positive cells was determined in three fields per well. A cell was scored as positive when it displayed distinct punctate red cytoplasmic fluorescence clearly above the faint, diffuse background observed in control cells. Scoring was performed by an investigator blinded to the experimental groups. Total cell number was determined from Hoechst-stained nuclei, and all images were acquired using identical exposure settings. Because MitoSOX Red reports oxidation by superoxide and, to a lesser extent, by other oxidants, and because its mitochondrial accumulation is dependent on membrane potential, the readout is reported as the percentage of MitoSOX-positive cells and is interpreted as an index of mitochondrial oxidant levels rather than as a direct measure of superoxide concentration.

### Western Blotting

Cells were seeded in T75 flasks at a density of 3 × 10⁵ cells per flask, differentiated, and treated as described above. Cells were then harvested by scraping and lysed in radioimmunoprecipitation assay (RIPA) Lysis and Extraction Buffer, containing protease and phosphatase inhibitors (Halt). Lysates were stored at −80 °C. Protein concentrations were determined using the bicinchoninic acid (BCA) assay according to the manufacturer’s instructions, with a BSA standard curve and absorbance measured at 562 nm. Equal amounts of protein (30 µg) were separated by 8% sodium dodecyl sulfate–polyacrylamide gel electrophoresis (SDS-PAGE) and transferred onto polyvinylidene fluoride (PVDF) membranes. Membranes were blocked with 5% (w/v) non-fat dry milk or 5% (w/v) BSA in Tris-buffered saline containing 0.1% Tween-20, according to the antibody manufacturer’s recommendations, and incubated overnight at 4 °C with primary antibodies against SIRT1, AMPK, phospho-AMPK (Thr172), AKT, phospho-AKT (Ser473), ERK1/2, phospho-ERK1/2 (Thr202/Tyr204), and β-actin. Antibodies against AMPK, p-AMPK, AKT, p-AKT, ERK1/2, and p-ERK1/2 were raised in rabbit, whereas those against SIRT1 and β-actin were raised in mouse. After incubation with the appropriate horseradish peroxidase (HRP)-conjugated secondary antibodies, immunoreactive bands were detected by chemiluminescence using Immobilon Forte HRP substrate and imaged with a ChemiDoc imaging system (Bio-Rad, Hercules, CA, USA). Phosphorylated and total proteins were detected on the same membrane after stripping and reprobing. Band densities were quantified using Image Lab 6.1 (Bio-Rad) and normalized to β-actin; phosphorylated proteins were additionally expressed relative to the corresponding total protein.

### Statistical Analysis

For all the statistical analyses, GraphPad Prism 10.3.1 (GraphPad Software, Boston, MA, USA; RRID:SCR_002798) was used. All experiments were performed with at least three independent biological replicates. The number of values per group (n) for each assay is given in the corresponding figure legend. For PI staining, the nine values per group correspond to three microscopic fields from each of three biological replicates. The normality of data distribution was assessed using the Shapiro–Wilk test. One-way ANOVA followed by Šídák’s multiple comparisons test was used to compare multiple groups with a normal distribution. Furthermore, the Kruskal–Wallis test with Dunn’s multiple comparison test was used to compare multiple groups without a normal distribution. For the PI, WST-8, neurite, and MitoSOX data, post hoc testing was restricted to two pre-specified comparisons: control versus rotenone and rotenone versus rotenone + LiCl. For the Western blot data, Šídák’s multiple comparisons test was applied to three pre-specified comparisons: control versus rotenone, rotenone versus rotenone + LiCl, and LiCl versus rotenone + LiCl. All the data are presented as the means ± standard errors of the means. In all the experiments, a p value of <0.05 was considered to indicate statistical significance. Test statistics, degrees of freedom, and exact p values are reported in the Results.

### Use of Generative Artificial Intelligence

The schematic overview of the experimental design (Fig. 1a) was drawn by the authors in Microsoft PowerPoint and subsequently refined for visual presentation using Gemini 3.1 Pro (Google). The tool was used solely to improve the layout and appearance of the author-drawn schematic; it was not used to generate, process, or analyze any experimental data or images, including microscopy images, Western blots, and graphs. The final schematic was checked by the authors for scientific accuracy. During the preparation of this manuscript, the authors used Claude Opus 5.5 (Anthropic) solely to improve the English grammar and language of the text. The tool was not used to generate, analyze, or interpret data, or to produce scientific content. The authors reviewed and edited all output and take full responsibility for the content of the publication.

## Results

### RA Differentiation Induces a Neuronal Phenotype in SH-SY5Y Cells

We first confirmed the efficacy of the differentiation protocol. Undifferentiated SH-SY5Y cells were small and rounded, grew in clusters, and lacked visible processes (Fig. 1b, top). After 7 days in Neurobasal medium containing RA and B27 supplement, the cells extended long, branching neurites that contacted neighboring cells and acquired the elongated cell bodies typical of neurons (Fig. 1b, bottom). Immunofluorescence staining revealed strong βIII-tubulin expression along the entire length of the neurites, confirming neuronal identity (Fig. 1c). Hoechst nuclear counterstaining enabled the quantification of cell number and neurites per cell in subsequent experiments.

### Low-Dose Rotenone Induces Modest Cytotoxicity without Reducing Metabolic Viability

Control cultures contained few PI-positive cells (Fig. 1d, e; Kruskal–Wallis test, H(3) = 16.20, p = 0.0010). Exposure to 10 pM rotenone for 96 h significantly increased the proportion of PI-positive cells (Dunn’s test, p = 0.0020 vs. control), indicating that even this low concentration caused measurable, albeit modest, cytotoxicity. LiCl alone did not significantly alter PI staining, whereas LiCl co-treatment significantly reduced the proportion of PI-positive cells compared with rotenone alone (p = 0.0007), to a level similar to that of the control group.

In contrast, the WST-8 assay revealed no significant reduction in metabolic activity in rotenone-treated cells compared with controls (Fig. 2a; Kruskal–Wallis test, H(3) = 4.214, p = 0.2509; Dunn’s test, p = 0.2946). Given the concurrent increase in PI positivity, however, this null result does not by itself establish that viability was preserved after 96 h of low-dose rotenone exposure. LiCl alone did not affect the WST-8 signal, and co-treatment produced a slight, non-significant increase in viability relative to rotenone alone (p = 0.1615).

**Fig. 2.**
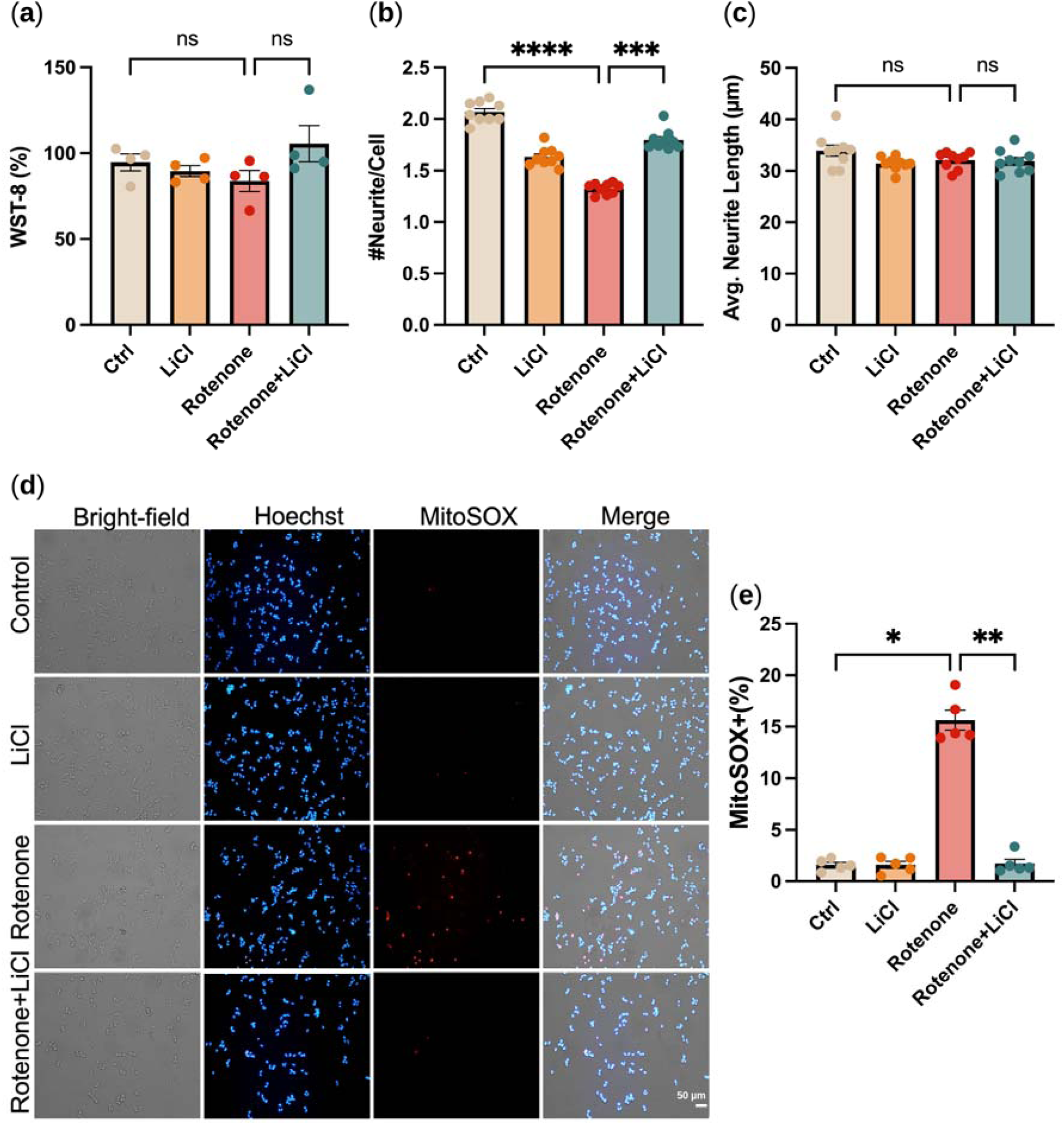
Metabolic viability, neurite outgrowth, and mitochondrial superoxide in differentiated SH-SY5Y cells following rotenone and LiCl treatment. **a** Cell viability assessed by the WST-8 assay. Rotenone (10 pM, 96 h) did not significantly reduce metabolic activity compared with control, and LiCl alone (1 mM, final 48 h) had no effect; co-treatment showed a non-significant trend toward increased viability relative to rotenone alone. **b** Number of neurites per cell. Rotenone significantly reduced neurite number compared with control (****p < 0.0001), and LiCl co-treatment significantly increased neurite number relative to rotenone alone (***p < 0.001). **c** Average neurite length did not differ significantly among groups, indicating that rotenone impaired neurite initiation but not elongation. In b, **c**, neurites ≥ 10 µm were traced manually in ImageJ. **d** Representative images of mitochondrial superoxide detected with MitoSOX Red. Bright-field, Hoechst 33342 (blue), MitoSOX Red, and merged images are shown for each group. Rotenone increased the number of MitoSOX-positive cells, visible as bright red puncta, whereas LiCl co-treatment reduced MitoSOX fluorescence; LiCl alone did not induce ROS production. Scale bar = 50 µm. **e** Quantification of MitoSOX-positive cells (%). Rotenone significantly increased the percentage of MitoSOX-positive cells compared with control, and LiCl co-treatment reduced it to near-baseline levels (*p < 0.05 and **p < 0.01, respectively). Data in **a, b, e** were tested for normality and analyzed using the Kruskal–Wallis test with Dunn’s multiple comparison test; data in c were tested for normality and analyzed using one-way ANOVA with Šídák’s multiple comparisons test. n = 4 (a), 9 (b, c), and 5 (e) per group. Ctrl, control; Avg., average. Data are presented as mean ± SEM; ns, not significant; *p < 0.05, **p < 0.01, ***p < 0.001, ****p < 0.0001.

### Rotenone Selectively Reduces Neurite Number without Affecting Neurite Length

Rotenone significantly reduced the number of neurites per cell compared with controls (Dunn’s test, p < 0.0001; Fig. 2b; Kruskal–Wallis test, H(3) = 31.15, p < 0.0001). LiCl co-treatment significantly increased neurite number relative to rotenone alone (p = 0.0007), although values remained below control levels. In contrast, average neurite length did not differ significantly among groups (Fig. 2c; one-way ANOVA, F(3, 32) = 2.276, p = 0.0986). Thus, rotenone impaired the initiation of new neurites but did not affect the elongation of existing neurites.

### LiCl Attenuates Rotenone-Induced Mitochondrial Superoxide Production

MitoSOX Red imaging revealed faint, diffuse fluorescence in control cells, whereas rotenone-treated cells displayed bright red cytoplasmic puncta, consistent with increased mitochondrial oxidant levels (Fig. 2d). Quantitative analysis showed that rotenone markedly increased the proportion of MitoSOX-positive cells compared with controls (Dunn’s test, p = 0.0206; Fig. 2e; Kruskal–Wallis test, H(3) = 10.79, p = 0.0129). LiCl alone did not alter mitochondrial superoxide levels, whereas LiCl co-treatment significantly reduced the proportion of MitoSOX-positive cells compared with rotenone alone (p = 0.0092), to near-baseline levels.

### Mild Rotenone Stress Does Not Alter SIRT1, AMPK, AKT, or ERK1/2 Signaling

To determine whether mild mitochondrial stress engaged canonical stress-response pathways, we examined SIRT1 protein levels and the phosphorylation status of AMPK, AKT, and ERK1/2 by Western blotting. SIRT1 protein levels did not differ significantly among groups (Fig. 3a; one-way ANOVA, F(3, 12) = 0.03621, p = 0.9903). Similarly, the ratios of phosphorylated to total AMPK (Thr172; Fig. 3b; F(3, 16) = 0.6753, p = 0.5797), AKT (Ser473; Fig. 3c; F(3, 24) = 0.6403, p = 0.5965), and ERK1/2 (Thr202/Tyr204; Fig. 3d; F(3, 8) = 0.6512, p = 0.6042) remained unchanged following treatment with rotenone, LiCl, or their combination. These results suggest that the stress induced by 10 pM rotenone remained below the threshold required to activate these pathways.

**Fig. 3.**
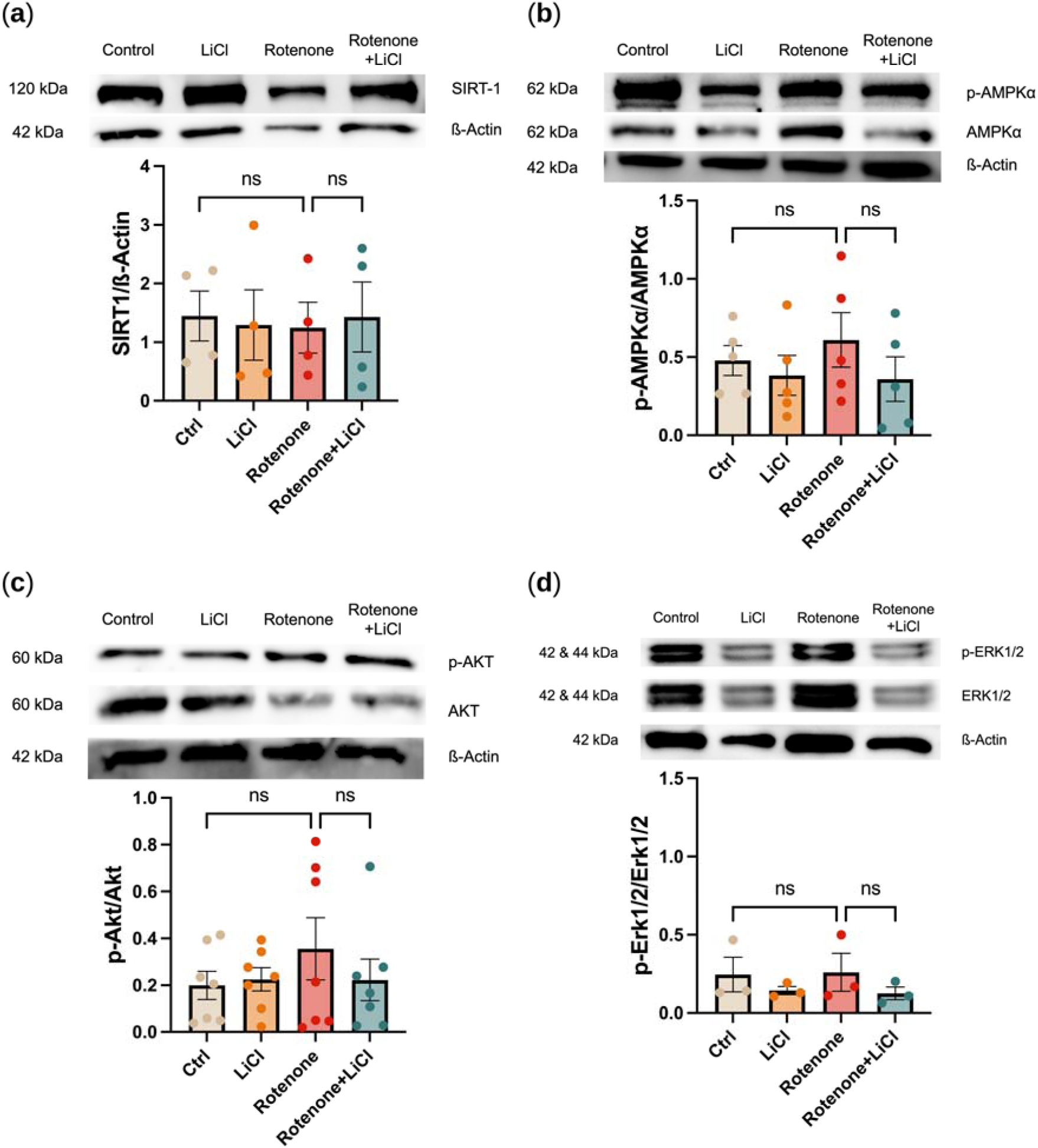
SIRT1 protein levels and AMPK, AKT, and ERK1/2 phosphorylation in differentiated SH-SY5Y cells following rotenone and LiCl treatment. Representative Western blots and densitometric quantification of **a** SIRT1 normalized to β-actin, **b** phospho-AMPK (Thr172) normalized to total AMPK, **c** phospho-AKT (Ser473) normalized to total AKT, and **d** phospho-ERK1/2 (Thr202/Tyr204) normalized to total ERK1/2. β-Actin was used as a loading control. Data were tested for normality and analyzed using one-way ANOVA followed by Šídák’s multiple comparisons test. No significant differences were detected among groups. n = 4 (a), 5 (b), 7 (c), and 3 (d) per group. Ctrl, control. Data are presented as mean ± SEM; ns, not significant.

## Discussion

In this study, we established a model of mild mitochondrial dysfunction in RA-differentiated SH-SY5Y cells using a picomolar concentration of rotenone, approximately 1000-fold lower than those typically used in previous studies. Rotenone increased mitochondrial oxidant levels and caused modest but measurable cytotoxicity in the absence of a detectable reduction in metabolic viability, and it selectively impaired neurite initiation while sparing neurite elongation. This distinguishes the present model from much of the rotenone literature, in which concentrations that kill 30–50% of cells within 24–48 h are commonly used (17–19). Such paradigms are useful for studying apoptosis but provide limited insight into how neurons respond to the chronic, low-grade stress thought to characterize early PD and the bioenergetic deficits proposed in BD.

Emerging evidence highlights the role of ROS-induced mitohormesis as a pivotal mechanism driving adaptive cellular resilience. Indeed, Yuyun et al. (20) reported that 12.5 nM rotenone induced a mitohormetic response in SH-SY5Y cells. However, a hormetic response would be expected to improve rather than impair cellular function. Instead, we observed impaired neurite initiation alongside elevated ROS, indicating that the cells survived but were functionally compromised. This distinction is important for disease modeling, since BD and early PD are not conditions in which neurons have successfully adapted to stress, but rather conditions in which stress has accumulated beyond the capacity for compensation.

The most notable finding of this study was that the number of neurites per cell was markedly reduced, whereas the average neurite length remained unaffected. Neurite initiation is metabolically demanding, requiring cytoskeletal reorganization together with the targeted recruitment and local maintenance of mitochondria at sites of process formation, which depend on mitochondrial trafficking and quality-control mechanisms (21, 22), whereas the elongation of an existing neurite is comparatively less costly. We therefore propose that mild mitochondrial stress impairs the capacity of neurons to initiate new processes without blocking the extension of processes already underway. This interpretation is consistent with previous reports that mitochondrial failure reduces neuritic complexity before causing somatic degeneration (23).

Despite evidence of mitochondrial oxidative stress, we detected no significant changes in SIRT1 protein levels or in the phosphorylation of AMPK, AKT, or ERK1/2. These pathways are typically activated in response to substantial metabolic stress, energy deficiency, or considerable mitochondrial impairment (10, 24). While AMPK functions as a cellular energy sensor, SIRT1 promotes mitochondrial biogenesis through peroxisome proliferator-activated receptor gamma coactivator 1-alpha (PGC-1α) and facilitates adaptation to energy stress (25). ERK1/2 and AKT signaling pathways generally promote neuronal survival and differentiation (26). Their stability in the present model therefore suggests that 10 pM rotenone induced stress below the threshold required to engage classical stress-response signaling, although transient or spatially restricted changes may have escaped detection at the single 96-h endpoint examined. This stability also indicates that growth factor signaling was preserved, which may prevent anoikis (detachment-induced apoptosis) and support the survival of the established neurite network despite the inhibition of new neurite formation. This observation is particularly relevant to BD, in which neuronal loss is minimal compared with neurodegenerative disorders and pathophysiology is thought to involve synaptic dysfunction and dendritic spine loss (5, 9) rather than the overt mitogen-activated protein kinase (MAPK)-mediated apoptosis described in SH-SY5Y cells exposed to high concentrations of rotenone (27); the present model thus reproduces a “stressed but alive” condition (28).

Lithium treatment significantly reduced mitochondrial superoxide levels and the proportion of PI-positive cells. Protective effects of lithium have previously been reported in rotenone-treated SH-SY5Y cells (29). Our results extend these findings by showing that lithium is also effective in differentiated, neuron-like cells exposed to mild rather than severe stress. Together with the absence of changes in metabolic viability, the reduction in mitochondrial superoxide supports a role for lithium as a mitochondrial stabilizer rather than a general metabolic activator. Lithium did not significantly alter SIRT1 levels or the phosphorylation of AMPK, AKT, or ERK1/2 in differentiated SH-SY5Y cells. Although this appears to contrast with previous reports, the discrepancy may be related to the lithium concentration and duration of exposure used in the present study. Myöhänen et al. (30) reported that 24-h exposure to 20 mM LiCl increased AKT and glycogen synthase kinase-3β (GSK3β) phosphorylation in SH-SY5Y and HEK-293 cells, a concentration well above the therapeutic range of approximately 0.8–2 mM, whereas we used a therapeutic concentration of 1 mM. Where lithium does act at therapeutic concentrations, its effect on AKT appears to be rapid: Chalecka-Franaszek and Chuang (31) found that a 30-min exposure increased AKT-1 phosphorylation and kinase activity in cerebellar granule neurons, with a maximal effect at 1 mM and no change in total AKT protein. The absence of AKT activation at our 48-h endpoint may therefore reflect the transient nature of such phosphorylation signals, possibly because the cells had reached a new homeostatic equilibrium. Furthermore, although lithium pre-treatment has been reported to raise SIRT1 levels alongside nuclear factor erythroid 2-related factor 2 (Nrf2), heme oxygenase-1 (HO-1), and superoxide dismutase (SOD) in a rat model of cerebral ischemia/reperfusion injury (32), the mild stress in the present model and the preservation of cell viability may not have required activation of a SIRT1-mediated rescue mechanism; instead, lithium may have exerted its protective effect by stabilizing mitochondrial function without inducing marked changes in basal signaling pathways.

The present model, characterized by mild oxidative stress, preserved viability, and subtle structural changes, resembles the early disease-related mitochondrial abnormalities. Moreover, the reduction in mitochondrial ROS by LiCl provides additional support for the view that the therapeutic efficacy of lithium in BD may be mediated, at least in part, by mitochondrial stabilization (5, 16). Given evidence that mitochondria-targeted therapies may be effective in neurodegenerative and neuropsychiatric disorders (33), this model offers a useful platform for studying early mitochondrial disease states and evaluating neuroprotective strategies.

This study has several limitations. First, all experiments were performed in a single cell line, RA-differentiated SH-SY5Y cells; although these cells display neuron-like features, they do not fully reproduce the properties of mature primary neurons, and the present findings should therefore be confirmed in additional neuronal models. Second, a single concentration of rotenone (10 pM) and of lithium (1 mM) and a single endpoint (96 h) were examined; dose–response and time-course analyses would help to define the dynamics of the mild mitochondrial dysfunction and of the protective effect of lithium. Third, mitochondrial function was assessed indirectly, through MitoSOX oxidation, metabolic viability, and cytotoxicity, whereas mitochondrial membrane potential, cellular ATP levels, and oxygen consumption (respirometry) were not measured. Consequently, inhibition of complex I was not demonstrated directly in the present model; because rotenone is generally reported to inhibit complex I at nanomolar concentrations, the mechanism by which 10 pM rotenone produces the observed phenotype over 96 h remains to be established, and the term mild mitochondrial dysfunction is used here to describe the resulting functional state rather than a verified bioenergetic lesion. Related to this, MitoSOX Red is not specific for superoxide, as it can be oxidized by other oxidants and accumulates in a membrane potential-dependent manner; because membrane potential was not measured in parallel, part of the apparent increase in signal may reflect altered dye loading, and the binary, threshold-based scoring applied here does not capture graded differences in fluorescence intensity. Finally, although the protective effects of lithium have been linked to the enhancement of autophagy (16, 29), autophagy and mitophagy markers were not assessed in the present study; the contribution of these pathways to the effects observed here therefore remains to be determined.

### Conclusion

This study establishes a physiologically relevant *in vitro* model of mild mitochondrial dysfunction in RA-differentiated SH-SY5Y cells. Exposure to 10 pM rotenone recapitulated features of the “silent” early pathology of PD and BD, including increased mitochondrial ROS and impaired neurite initiation, with only modest cell death and without activation of canonical stress-response signaling. LiCl co-treatment attenuated oxidative stress and cytotoxicity, and partially restored neurite formation. Future studies applying this paradigm to induced pluripotent stem cell (iPSC)-derived neurons from patients with BD and PD, combining it with respirometry and autophagy/mitophagy profiling, and extending it to three-dimensional or multicellular systems will help clarify how lithium exerts its protective effects and whether disease-relevant neurons are more vulnerable to mild mitochondrial stress.

## Statements

## Acknowledgement

The authors thank Yusuf Güdücü and Hüseyin Kocakuşak for their technical assistance. This article is based on the master’s thesis of B.G. (34).

## Statement of Ethics

This study protocol was reviewed and approved by the Izmir Biomedicine and Genome Center Non-Interventional Research Ethics Committee (IBG-GOEK), Izmir, Türkiye, approval number 2025-005 (date of approval 12 August 2025). The study was conducted exclusively in a commercially available, established human cell line (SH-SY5Y; ATCC CRL-2266) and did not involve human participants, human tissue samples, or animals; therefore, written informed consent was not required.

## Conflict of Interest Statement

The authors have no conflicts of interest to declare.

## Funding Sources

None.

## Author Contributions

B.G.: conceptualization, methodology, validation, formal analysis, investigation, data curation, writing – original draft, writing – review and editing, visualization, and project administration. B.E.G.: writing – review and editing. S.B.: conceptualization and writing – review and editing. D.C.: conceptualization and writing – review and editing. K.U.T.: data curation, writing – review and editing, and supervision. S.G.: resources, writing – review and editing, supervision, and project administration. All authors read and approved the final manuscript.

## Data Availability Statement

The original microscopy images and uncropped Western blot images supporting the findings of this study are available from the corresponding author upon reasonable request. The remaining data that support the findings of this study are not publicly available because they form part of an ongoing research project but are available from the corresponding author upon reasonable request.

## Notes

### Competing Interest Statement

The authors have declared no competing interest.

